# Microtubule network remodeling modulates human placenta trophoblast function

**DOI:** 10.64898/2026.12.23.776428

**Authors:** Veronica J. Farmer, Kelly Y. Gim, Amy S. Gladfelter

## Abstract

The syncytiotrophoblast (STB) is a multinucleated epithelium mediating nutrient and hormone exchange in the human placenta that forms through the continuous fusion of cytotrophoblasts (CTBs). How the cytoskeleton supports fusion of CTBs and subsequently reorganizes to accommodate the distinct demands of the multinucleated state remain unknown. Here, we show that CTB-to-STB differentiation is accompanied by a shift from a dense, radial, centrosome-nucleated microtubule network to a disordered, Golgi-nucleated isotropic network. We show the microtubule-associated protein, MAP7, and the tubulin isotype, β3-tubulin, function in both the growth and function of the STB. Specifically, MAP7 is required for efficient fusion, and its loss decreases both intracellular pools and secretion of the hormone hCG. In the STB, we see preferential expression of the tubulin isotype, TUBB3, and its loss increases intracellular hCG while reducing secretion. This work characterizes changes in the microtubule network that impact STB formation and function, which is essential for the human placenta and fetal development.

**SUMMARY:** Microtubule networks are remodeled during trophoblast fusion, switching from centrosome- to Golgi-based nucleation and acquiring tubulin isotype- and motor-specific machinery. Remodeling supports cell fusion and hormone secretion in the syncytiotrophoblast, the specialized epithelium mediating maternal-fetal exchange in the human placenta.

## INTRODUCTION

Trophoblasts are fetally-derived, extra-embryonic cells that build and carry out essential functions of the placenta, the organ responsible for all nutrient, gas, and waste exchange between mother and fetus. Cytotrophoblasts (CTBs), a proliferative progenitor population, follow one of two differentiation paths^1–3^. A subset become invasive extravillous trophoblasts (EVTs) that tunnel into the uterine wall^4–6^ to remodel maternal spiral arteries and convert them into high-flow, low-resistance conduits of maternal blood^7, 8^. Alternatively, many CTBs fuse into the syncytiotrophoblast (STB), a single continuous multinucleate cell that covers the surface of villous trees that project into the intervillous space with the maternal bloodstream^9, 10^. The STB is the interface between mother and fetus with 12-14 m^2^ of surface area and billions of nuclei at term^11,12^. It is thought that every molecule of nutrients, gas, hormones, and waste needed to support pregnancy is exchanged across the STB between maternal blood and fetal tissue^13, 14^. The STB must continually grow to keep up with the demands of the growing fetus while sustaining its core functions^15^, such as transport and secretion of pregnancy hormones like human chorionic gonadotropin (hCG) and human placental lactogen (hPL)^13, 16, 17^. Because the STB is terminally differentiated and does not undergo cell division, its surface area and secretory output increase during gestation through continuous fusion of CTBs into the existing STB^10, 11^. Disruptions in STB growth are associated with pregnancy disorders, including preeclampsia and fetal growth restriction^10, 18–20^. Despite its critical physiological roles in pregnancy, the cell biology of the formation and function of the STB remains underexplored.

The STB is a tissue-sized cell in which organelles are distributed across a cytoplasm containing billions of nuclei^11^ and vesicle trafficking and polarized secretion must be spatially organized. Specialized organelle positioning and membrane trafficking are recurring features of differentiated cells such as the Golgi in neurons^21^, the apical membrane in epithelial cells^22, 23^, and the nucleus in myoblasts^24, 25^. In many cell types, these processes rely on the continuous rearrangement of the microtubule cytoskeleton^22, 26–29^, which is often accompanied by a shift away from centrosome-based microtubule nucleation toward alternative organizing centers^30–32^. Furthermore, differentiated cells often express a distinct repertoire of tubulin isotypes^33, 34^ and microtubule-associated proteins (MAPs) that tune network stability and compatibility with specific motor proteins^35–39^. Whether the microtubule network is remodeled for trophoblast-specific tasks has not been characterized.

Unlike differentiation processes that proceed by gradual changes in a progenitor, CTB-to-STB differentiation includes a fusion step in which two distinct cytoplasms merge, posing distinct challenges for maintaining and remodeling the cytoskeleton. Hormone secretion, one of the STB’s defining outputs, is likely supported by microtubule-based transport of secretory vesicles from the Golgi to the plasma membrane as in other cell types^40–42^, and in primary term trophoblasts the microtubule polymerization inhibitor colchicine decreases β-hCG secretion^43^. More recently, tubulin detyrosination, a mark associated with long-lived microtubules^44–46^ and selective motor recruitment^47–49^, was implicated in promoting STB formation^50^, and along the invasive trajectory the microtubule destabilizer stathmin modulates EVTs proliferation, migration, and invasion^51, 52^. Still unknown is whether and how CTBs and STBs differ in microtubule network architecture, whether the STB relies on the centrosome or an alternative organizing center, and whether the microtubule-associated machinery is specialized for this transition.

Here we show that CTB-to-STB differentiation remodels the microtubule network, from a radial, centrosome-nucleated array to a disordered, Golgi-nucleated one, accompanied by changes in the composition of tubulin isotypes and MAPs. This transition contributes to appropriate cell-cell fusion and hormone trafficking, linking microtubule regulation to placenta formation and function.

## RESULTS

### The microtubule network is reorganized during CTB-to-STB differentiation

To examine the organization of microtubules in CTBs and STBs, we used primary human trophoblasts isolated from term placentas and maintained as 3D organoids embedded in Matrigel^53, 54^ (**Fig 1A**). We have previously shown this culture method produces trophoblast organoids that retain many of the transcriptional signatures seen *in utero*^55^. Importantly, these primary cells can be grown in both 3D and 2D (**Fig 1A**), making them a tractable model system for visualizing the microtubule cytoskeleton in the human placenta using high resolution microscopy. Primary cells were cultured in 3D in Matrigel domes for 7-10 days, until they were 200-500 µm, and fixed, embedded, and sectioned. 2D cultures were produced by dissociating organoids into single cells and seeding CTBs onto Matrigel-coated glass coverslips for 48 hours to allow attachment, proliferation, and fusion, before fixation. Trophoblast identity was determined using established markers; the placenta-specific β subunit of hCG^1^ (β-hCG) to detect STBs (**Fig 1B, C**) and YAP1^56^ (**Fig 1C**) to detect CTBs.

**Figure 1:**
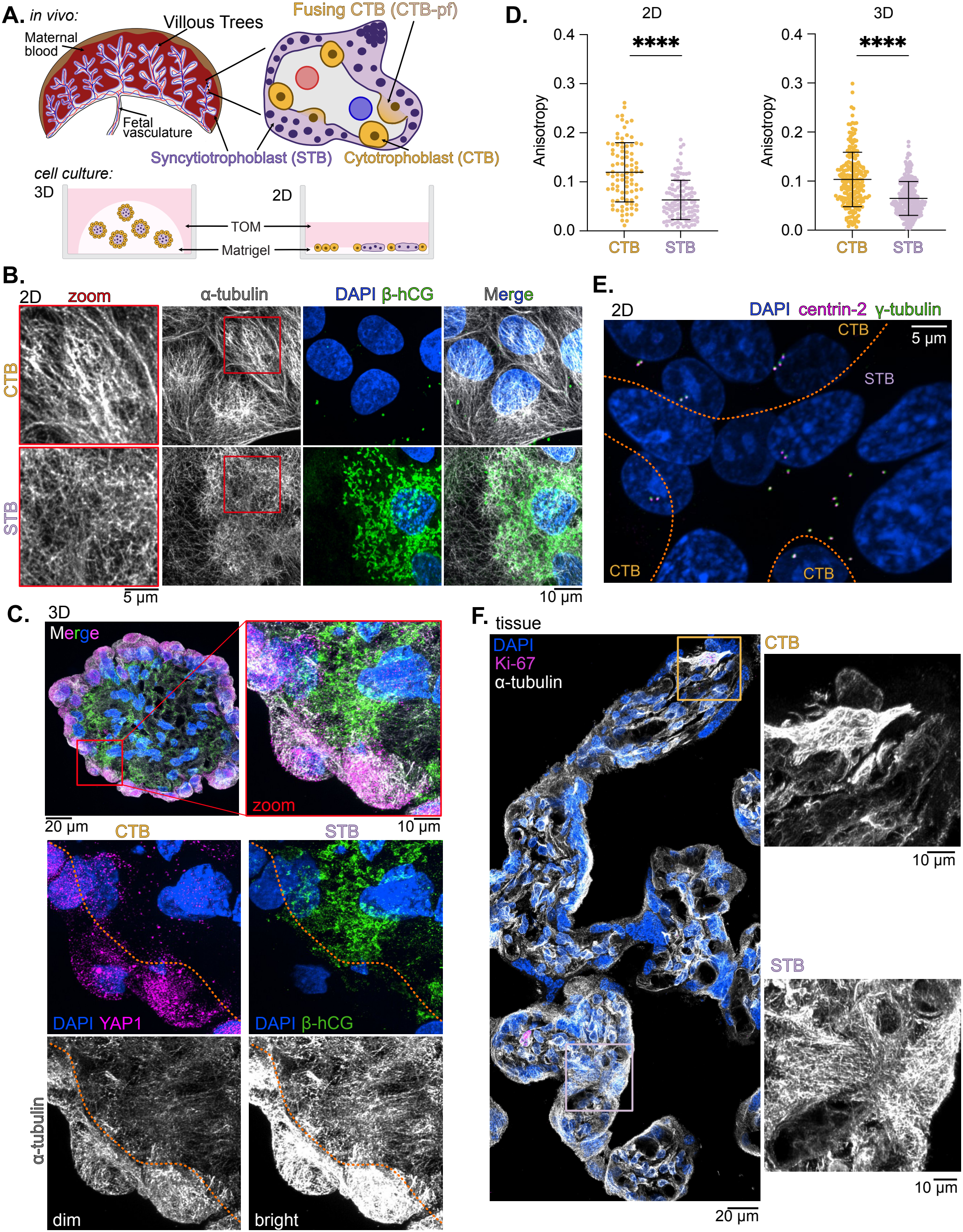
The microtubule network changes during CTB-to-STB differentiation. **A.** Top: Schematic of human placenta structure and trophoblast differentiation in vivo. Bottom: Schematic of 3D and 2D culture methods. **B.** Primary trophoblasts plated in 2D, fixed, and immunostained for β-hCG, to delineate the STBs, and α-tubulin. Red boxes are zoom-ins and orange dotted lines are boundaries between CTB and STB. Maximum intensity z projection. **C.** Primary trophoblasts grown in 3D, fixed, embedded, sectioned, and immunostained for α-tubulin, β-hCG (STB), and YAP1 (CTB). Red box is a zoom-in, and orange dotted lines delineate boundary between CTBs and STB. The microtubule network is shown with a dim display brightness to clearly visualize the CTB network, and a bright display brightness to clearly visualize the STB network. Maximum intensity z projection. **D.** Anisotropy of the microtubule network in 2D (left) and 3D (right) cultures was quantified from a maximum intensity z projection of 10 µm. Each point represents the anisotropy of the microtubule network within a 20 µm^2^ area. At least 10 images from 2 experimental days (> 20 images) were analyzed. 2D: CTB, 0.12 ± 0.06, mean ± SD; STB, 0.06 ± 0.04; p < 0.0001, unpaired Welch’s t test. 3D: CTB, 0.10 ± 0.06, mean ± SD; STB, 0.07 ± 0.03; p < 0.0001, unpaired Welch’s t test. **E.** Primary trophoblasts plated in 2D, fixed, and immunostained for centrin-2 and γ -tubulin, marking centrosomes. Maximum intensity z projection. **F.** Term tissue was fixed, embedded, sectioned, and immunostained for Ki-67, to mark CTBs, and α-tubulin. Yellow box marks CTB zoom-in and purple box marks STB zoom-in. Maximum intensity z projection of a 10 µm tissue slice.

In CTBs, microtubules formed a dense, radially organized array of filaments concentrated around one or two microtubule organizing centers (MTOCs), a configuration characteristic of a mononucleate, proliferative cell (**Fig 1B, C**). Indeed, we saw cells in all phases of the cell cycle (**Fig S1A**), and that the MTOCs were marked by centrin-2 and γ-tubulin (**Fig 1E**). In the STB, the centrosomes appeared to migrate away from their nucleus and disengage (**Fig 1E**). Instead of a radial organization of microtubules, STBs have an anisotropic network that lacked any clear, single MTOC. This morphological difference was quantified by measuring network anisotropy, a metric of filament alignment^57^, where perfectly aligned filaments have an anisotropy of 1 and misaligned filaments have an anisotropy of 0. In both 2D and 3D cultures, STB networks had significantly lower filament alignment compared to CTB microtubule networks (**Fig 1D**). Both 2D and 3D cell culture techniques displayed comparable morphological changes in the microtubule networks (**Fig 1B-D**).

Importantly, these morphological changes between the CTBs and STBs were also present in the primary tissue collected at delivery. In primary tissue, CTB microtubules are concentrated on one side of the nucleus where they are densely packed whereas in the STB, microtubules appeared as discrete filaments that resembled a mesh-like-network (**Fig 1F**). Anisotropy could not be measured in primary tissue due to the compactness of the cells.

These results indicate that the organoids recapitulate microtubule processes occurring in utero and establish that the CTB-to-STB transition is accompanied by a shift from a dense, radial, centrally organized microtubule network to a sparser, disordered mesh. The centrosome-to-noncentrosomal change is similar to what is documented in neurons, epithelial cells, and skeletal muscle^30, 31^. These observations raise the question of how the microtubule network transitions into a distinct architecture as part of the differentiation process.

### MAP7 is enriched in a subset of CTBs and contributes to cell fusion

To begin to determine if microtubule network architecture remodeling is important for STB formation and function, we next looked for regulators of microtubules that may be associated with differentiation. Our previously published single nucleus RNA sequencing (snRNA-seq) data^55^ indicated that expression of members of the MAP7 family, specifically paralogs *MAP7* and *MAP7D1*, increased CTB nuclei poised to fuse (CTB-pf) (**Fig 2A**). We observed MAP7 localized to microtubules adjacent to a subset of CTB nuclei, that we speculate may be about to fuse (**Fig 2B**). The most widely used molecular marker of pre-fusion CTBs is *ERVFRD-1*^58–60^, however there are no commercial antibodies that recognize this, so we were unable to directly confirm the hypothesis that MAP7 is indeed enriched in pre-fusion CTBs. However, the cells with MAP7 enrichment were almost always (88%, N = 64 MAP7 enriched CTBs) neighboring a STB, supporting the hypothesis that these CTBs might be poised to fuse. The timing of *MAP7* expression and the spatial pattern of MAP7 localization puts it in position to contribute to fusion.

**Figure 2:**
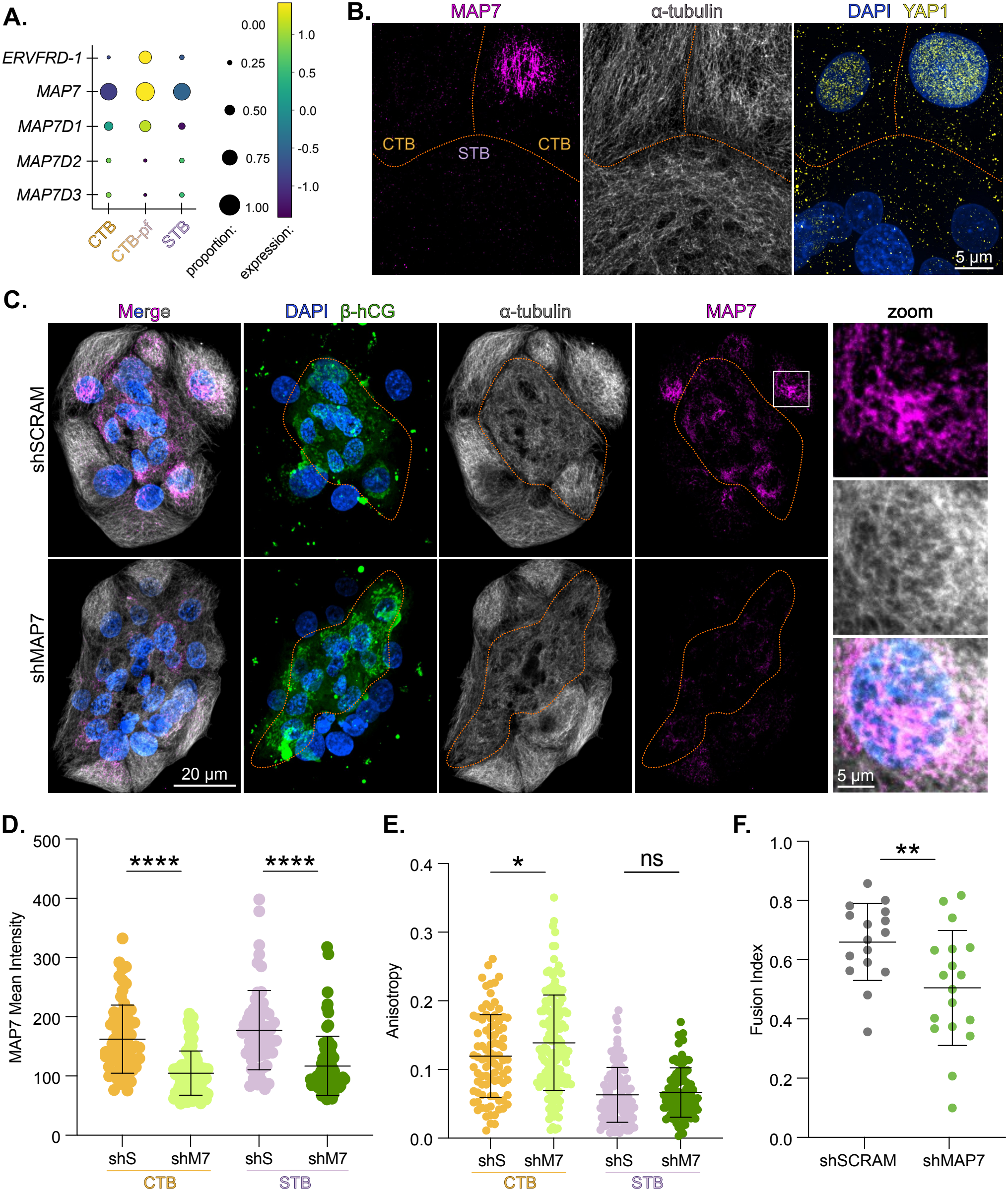
MAP7 is enriched on microtubules adjacent to a subset of CTB nuclei and required for efficient cell-cell fusion. **A.** Dot plot of *ERVFRD-1*, which encodes the fusogen syncytin-2, and *MAP7* family members across CTB-to-STB differentiation in primary trophoblasts grown in 3D (dataset previously published^55^). Dot size is proportion of nuclei in each compartment expressing the gene; dot color is mean normalized expression (log1p of counts per 10,000 UMIs), z-scored across compartments and clipped at ±2.5. **B.** Primary trophoblasts plated in 2D, fixed, and immunostained for MAP7, YAP1 (CTBs), and α-tubulin. Cell boundaries are delineated by orange dotted lines. CTBs have one YAP1-positive nucleus, and STBs have multiple YAP1-negative nuclei. Maximum intensity z projection. **C.** Primary trophoblasts were transduced with a scrambled control shRNA (shSCRAM) or a shRNA targeting *MAP7* (shMAP7), plated in 2D, fixed, and immunostained for α-tubulin, β-hCG (STB), and MAP7. Orange dotted line delineates CTB and STB areas. White box is zoom-in of a predicted CTB-pf, based on MAP7 localization. Maximum intensity z projection. **D.** Quantification of MAP7 signal from cells in **C** confirms knockdown. Each dot represents the average intensity of CTB and STB areas in a single maximum intensity z projection of 10 µm. At least 7 images per condition from 2 experimental days (> 14 images) were analyzed. CTB: shSCRAM, 160 ± 60, mean ± SD; shMAP7, 100 ± 40; p < 0.0001, unpaired Welch’s t test. STB: shSCRAM, 180 ± 70, mean ± SD; shMAP7, 120 ± 50; p < 0.0001. **E.** Knockdown of *MAP7* does not impact anisotropy of microtubule network in STBs but does result in a slightly more aligned network in CTBs. Each point represents the anisotropy of the microtubule network within a 20 µm^2^ area of a maximum intensity z projection. At least 7 images per condition from 2 experimental days (> 14 images) were analyzed. CTB: shSCRAM, 0.12 ± 0.06, mean ± SD; shMAP7, 0.14 ± 0.07; p = 0.0226, unpaired Welch’s t test. STB: shSCRAM, 0.06 ± 0.04, mean ± SD; shMAP7, 0.07 ± 0.04; p = 0.5268, unpaired Welch’s t test. **F.** Knockdown of *MAP7* significantly decreases fusion index (# STB nuclei/(# CTB + STB nuclei)) compared to control. Each dot is the average fusion index of a single maximum intensity z projection image. At least 7 images per condition from 2 experimental days (> 14 images) were analyzed. shSCRAM, 0.7 ± 0.1, mean ± SD; shMAP7, 0.5 ± 0.2; p = 0.0097, unpaired Welch’s t test.

To determine if MAP7 is needed for trophoblast fusion or microtubule reorganization in STBs, we depleted it using shRNA (**Fig 2C**). Knockdown was accompanied by a corresponding decrease in mean MAP7 intensity in both CTBs and STBs compared to scrambled control (**Fig 2C, D**). Loss of MAP7 modestly increased the anisotropy of the CTB microtubule network relative to control (**Fig 2E**), indicating a small shift toward a more aligned network in the CTB in the absence of MAP7. More notably, MAP7 depletion significantly decreased the cell fusion index (# STB nuclei/(# CTB + STB nuclei)) relative to control (**Fig 2F**), demonstrating that MAP7 contributes to fusion thus promoting CTB-to-STB differentiation. Together, these observations suggest specialization of the microtubule network begins prior to cell fusion and that MAP7 may represent a candidate marker of fusion-competent CTB.

Both MAP7 and MAP7D1 are well-characterized to recruit and tether kinesin-1 to microtubules to regulate kinesin-based transport^61–66^ and have roles in nuclear positioning^67^. In another syncytium, skeletal muscle, MAP7 binds to the kinesin-1 Kif5b and tethers it to microtubules to position myonuclei, and loss of MAP7 results in mispositioned nuclei and impaired muscle function^67^. The enrichment of MAP7 along microtubules adjacent to nuclei in CTBs poised to fuse suggests that a similar MAP7-kinesin-1 interaction could help incorporate and/or position the nuclei into the STB. Identification of MAP7 as a novel CBT-pf marker provides the field with a new way to identify fusion-competent cells, making the study of trophoblast fusion more accessible. Together with the work demonstrating that tubulin detyrosination promotes STB formation^50^, we now have two independent microtubule-based requirements for fusion, indicating that proper regulation of the microtubule network is important for CTB-to-STB differentiation.

### β3-tubulin is STB specific and differentially regulates hCG secretion compared to MAP7

While MAPs such as MAP7 can regulate motor recruitment and processivity directly^35, 64, 68–75^, cells can also tune motor behavior by altering the composition of the microtubule polymer itself^29, 38, 76^. We next asked whether the CTB-to-STB transition is accompanied by changes in the tubulin isotypes expressed. Our snRNA-seq^55^ indicated that the major tubulin isotypes expressed in trophoblasts, *TUBB*, *TUBB6*, *TUBA1B*, and *TUBA1C*, all had reduced expression levels in CTB-pf and STB nuclei compared to CTB nuclei (**Fig 3A**). In contrast, only one isotype, *TUBB3* (β3-tubulin), had increased expression in both CTB-pf and STB nuclei (**Fig 3A**). Immunofluorescence staining with an isotype-specific antibody for β3-tubulin confirmed that this tubulin isotype is preferentially enriched in the STB where it colocalizes with α-tubulin (**Fig 3B**). In contrast, CTBs showed little to no detectable β3-tubulin signal (**Fig 3B**).

**Figure 3:**
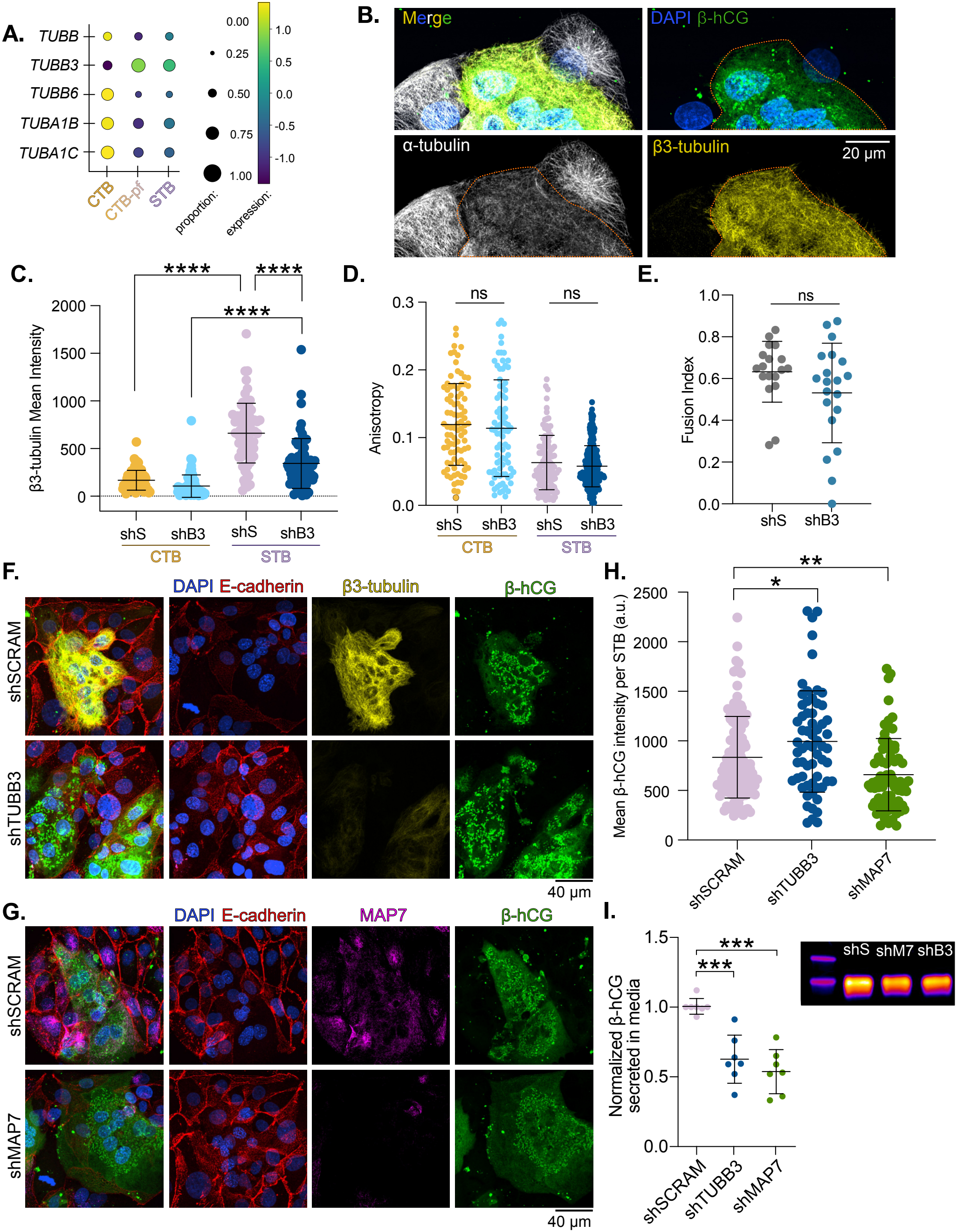
β3-tubulin is a STB-specific tubulin isotype, and both MAP7 & β3-tubulin impact hCG levels. **A.** Dot plot of the tubulin isotypes, *TUBB*, *TUBB3*, *TUBB6*, *TUBA1B* and *TUBA1C*, primarily expressed in primary trophoblasts grown in 3D, across the CTB-to-STB trajectory (dataset previously published^55^). Dot size, proportion of nuclei in each compartment expressing the gene; dot color, mean normalized expression (log1p of counts per 10,000 UMIs), z-scored across compartments and clipped at ±2.5. **B.** Primary trophoblasts plated in 2D, fixed, and immunostained for β3-tubulin, β-hCG (STB), and α-tubulin. Orange dotted line delineated STB and CTBs. Maximum intensity z projection. **C.** Primary trophoblasts were transduced with a scrambled control shRNA (shSCRAM) or a shRNA targeting *TUBB3* (shTUBB3), plated in 2D, fixed, immunostained, and β3-tubulin signal was quantified to confirm STB specificity and knockdown. Each dot represents the average intensity of β3-tubulin in a maximum intensity z projection. At least 8 images per condition from 2 experimental days (> 16 images) were analyzed. shSCRAM: CTB, 200 ± 100, mean ± SD; STB, 700 ± 300; p < 0.0001, unpaired Welch’s t test. shTUBB3: CTB, 100 ± 100, mean ± SD; STB, 300 ± 300; p < 0.0001. STB: shSCRAM v shTUBB3, p < 0.0001. **D.** Knockdown of *TUBB3* does not impact anisotropy of microtubules in either CTBs or STBs. Each point represents the anisotropy of the microtubule network within a 20 µm^2^ area of a maximum intensity z projection. At least 8 images per condition from 2 experimental days (> 16 images) were analyzed. CTB: shSCRAM, 0.12 ± 0.06, mean ± SD; shTUBB3, 0.11 ± 0.07; p = 0.5864, unpaired Welch’s t test. STB: shSCRAM, 0.06 ± 0.04; shTUBB3, 0.06 ± 0.03; p = 0.2135, unpaired Welch’s t test. **E.** Knockdown of *TUBB3* does not impact fusion index. Each dot is the average fusion index of a single maximum intensity z projection image. At least 8 images per condition from 2 experimental days (> 16 images) were analyzed. shSCRAM, 0.6 ± 0.2, mean ± SD; shTUBB3, 0.5 ± 0.2; p = 0.1194, unpaired Welch’s t test. **F-G.** Primary trophoblasts were transduced with a scrambled control shRNA (shSCRAM) or a shRNA targeting *MAP7* (shMAP7) or *TUBB3* (shTUBB3), plated in 2D, fixed, and immunostained for E-cadherin (cell boundaries), β-hCG (STB), and either β3-tubulin (**F**) or MAP7 (**G**). Maximum intensity z projections. **H.** Quantification of intracellular β-hCG intensity from **F** and **G** show an increase after *TUBB3* knockdown and a decrease after *MAP7* knockdown. Each dot represents the mean β-hCG intensity within the STB area of a single image. At least 7 images per condition from 2 experimental days (> 14 images) were analyzed. shSCRAM, 800 ± 400, mean ± SD; shTUBB3, 1000 ± 500; p = 0.0360, unpaired Welch’s t test; shMAP7, 700 ± 300; p = 0.0023. **I.** Normalized bulk β-hCG secreted in media from 3D primary trophoblasts transduced with a scrambled control shRNA (shSCRAM) or a shRNA targeting *MAP7* (shMAP7) or *TUBB3* (shTUBB3). Conditioned media was collected after 24 hours and run on an SDS-PAGE gel, transferred, and blotted for β-hCG and SDC-1. Intensity of the β-hCG band was normalized to SDC-1, a bulk STB protein, to control for amount of STB. 3 experimental repeats were run, 2 in triplicate, 1 once. shSCRAM, 1.006 ± 0.057, mean ± SD; shTUBB3, 0.63 ± 0.173; p = 0.0008, unpaired Welch’s t test; shMAP7, 0.538 ± 0.158; p = 0.0001.

To test whether β3-tubulin contributes to STB formation, we used shRNA to deplete *TUBB3*, which resulted in a partial knockdown (**Fig 3C and S3A**). We did not observe any obvious defect in microtubule organization across the two cell-types, as anisotropy still decreased over the course of differentiation in *TUBB3*-knockdown cells (**Fig 3D**). Knockdown of *TUBB3* had no dramatic change on fusion index (**Fig 3E**), suggesting its functions lay downstream of CTB fusion. This prompted us to ask if β3-tubulin was important for secretion of hCG, one of the key functions of the STB. Knockdown of *TUBB3* led to a significant increase in STB intracellular β-hCG levels (**Fig 3F, H**), and media collected from *TUBB3*-knockdown cells had slightly less β-hCG (**Fig 3I**), suggesting that β3-tubulin may facilitate secretion of hCG. In contrast, *MAP7* knockdown significantly reduced intracellular β-hCG levels relative to control (**Fig 3G, H**), as well as moderately decreased secreted β-hCG in the media (**Fig 3I**). Knowing that *MAP7* knockdown reduced the fusion index, we used SDC1 which is broadly expressed by STBs^77^ as a control to ensure secretion was compared from the same amount of total STB in culture (**Fig S3B**). Reduced fusion and intracellular hCG may reinforce each other, as secreted hCG binds to hCG/LH receptors on both CTBs and STBs to promote differentiation through cAMP/PKA signaling^78, 79^, and our data does not distinguish this from a direct role for MAP7 in hCG trafficking. These data suggest that a reorganization of the microtubule network architecture in the CTB-to-STB transition is accompanied by changes in the composition of proteins that influence the microtubule network, and that these changes are required for both formation of the STB and optimal hormone secretion.

Both MAP7 and β3-tubulin regulate kinesin-1 directly in other cell types, in opposing directions; MAP7 links kinesin-1 to microtubules, increasing both its recruitment and processivity, whereas β3-tubulin reduces kinesin-1 processivity in vitro, however, polyglutamylation of tubulin’s C-terminal tail reverses this and promotes processivity. We therefore examined the localization of Kif5b, the kinesin-1 that likely carries Golgi-derived secretory vesicles to the cell cortex. In control cells, Kif5b signal was dim and diffuse throughout the cytoplasm (**Fig S3C**). Both *MAP7*- and *TUBB3*-knockdown cells had increased Kif5b signal that was concentrated at the cell cortex, relative to control (**Fig S3C**). These data suggest that changes in the composition of the microtubule network and its regulators are required for proper kinesin-1 transport in the STB, which can in turn impact STB function. In neurons, which depend on kinesin-1 transport, β3-tubulin is extensively polyglutamylated^80, 81^ and disease mutations at the kinesin-binding interface of β3-tubulin reduce kinesin-1 binding and disrupt axonal transport resulting in disease^82, 83^.

### A centrosome-to-Golgi switch in microtubule nucleation accompanies Golgi remodeling during STB differentiation

While MAP7 and β3-tubulin contribute to the functional remodeling of the microtubule network in differentiation of the STB, they do not appear to drive the distinct network architectures observed in the STB. This prompted us to test the hypothesis that STB microtubule organization may be established through changes in MTOCs. We hypothesized that Golgi-dependent microtubule nucleation may drive microtubule network architecture remodeling in the STB since the Golgi is known to nucleate microtubules in some other systems^84–86^. In CTBs, the Golgi (marked by GM130) forms thin, ribbon-like structures with a spatially polarized distribution localizing to one side of the nucleus (**Fig 4A**). In the STB, the Golgi is not polarized and typically dispersed amongst the multiple clustered nuclei and formed more bulbous and round-appearing substructures (**Fig 4A**). To quantify this reorganization, we segmented GM130 volume in 3D and compared CTBs and STBs within the same images of 2D trophoblasts. Consistent with the apparent loss of spatial polarization, STB Golgi were distributed around the nucleus rather than to one side like CTB Golgi (**Fig 4B**; circular variance). In STBs, volume of Golgi per nucleus significantly increased (**Fig 4C**) and Golgi were present in a larger z-range compared to CTBs (**Fig 4D**).

**Figure 4:**
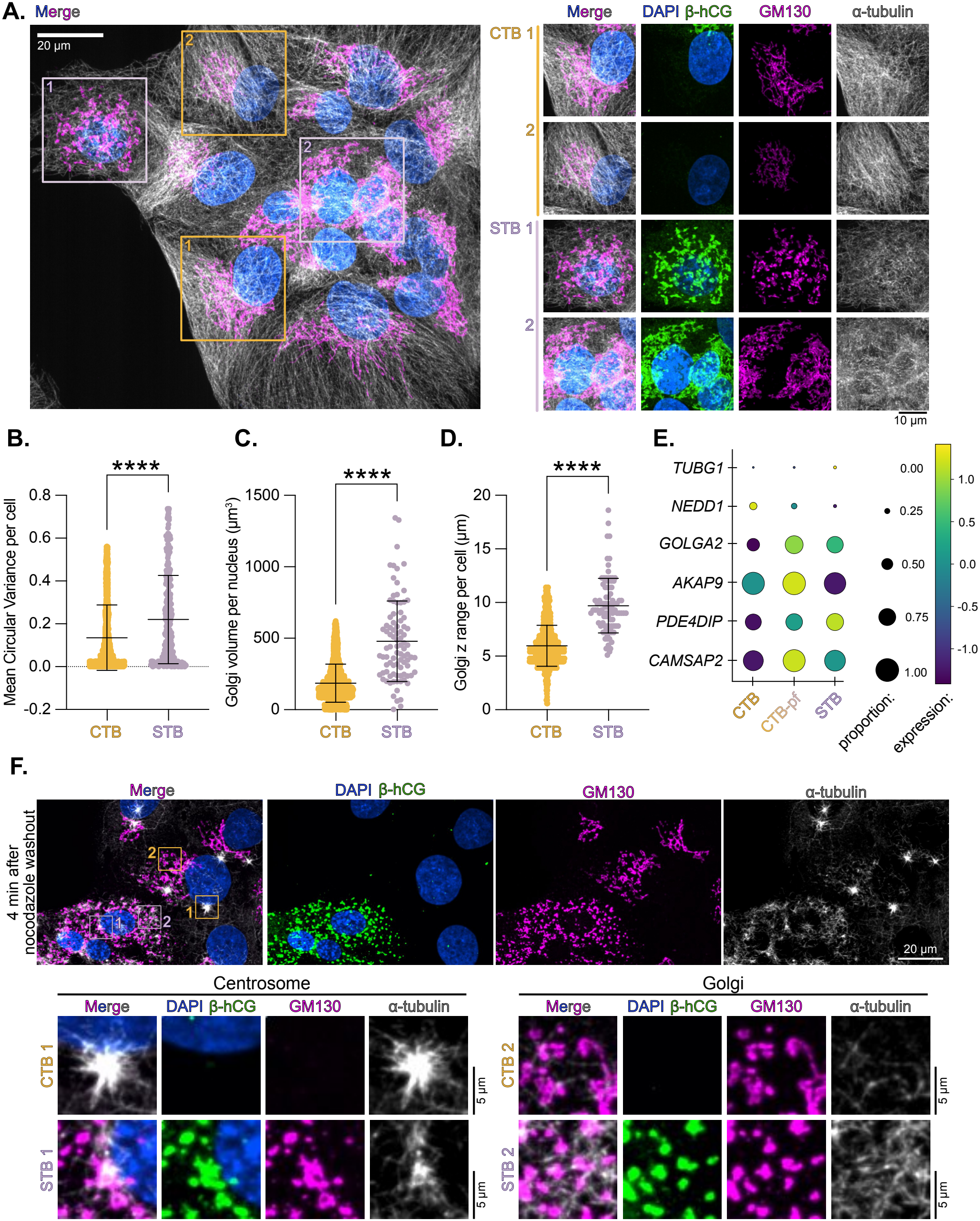
Microtubule nucleation occurs at a reorganized Golgi in the STB. **A.** Primary trophoblasts plated in 2D were fixed and immunostained. Golgi, marked by GM130, in CTBs is polarized, localizing to the side of the nucleus furthest away from the STB. Golgi in STB lose polarization and co-localize with β-hCG. **B-D.** Golgi network of 2D trophoblasts was quantified in 3D from z-stacks. Each point represents the mean circular variance per cell (**B**; CTB, 0.1 ± 0.2, mean ± SD; STB, 0.2 ± 0.2; p < 0.0001, unpaired Welch’s t test), the Golgi volume per nucleus (**C**; CTB, 200 ± 100 µm^3^, mean ± SD; STB, 500 ± 300 µm^3^; p < 0.0001, unpaired Welch’s t test), and the z-range the Golgi occupied per cell (**D**; CTB, 6 ± 2 µm, mean ± SD; STB, 10 ± 3 µm; p < 0.0001, unpaired Welch’s t test). **E.** Dot plot of genes encoding microtubule nucleation and Golgi-tethering machinery in primary trophoblasts grown in 3D, across the CTB-to-STB trajectory (dataset previously published^55^). Dot size, proportion of nuclei in each compartment expressing the gene; dot color, mean normalized expression (log1p of counts per 10,000 UMIs), z-scored across compartments and clipped at ±2.5. **F.** Primary trophoblasts plated in 2D were fixed 4 min after nocodazole washout and immunostained for GM130, α-tubulin and β-hCG (STB). Zoom-in regions are grouped by nucleation site, regions labeled 1 (left) are centered on centrosomes and regions labeled 2 (right) on Golgi, and by cell identity, CTBs are yellow boxes and STBs are purple boxes. Microtubules regrew from centrosomes in CTBs, and from both centrosomes and Golgi in STBs. Centrosomes were identified by aster morphology; nucleation sites were scored qualitatively. Maximum intensity z projections are shown.

The loss of radial microtubule organization in the STB suggested that the centrosome, which nucleates the aster-like arrays characteristic of CTBs, might no longer serve as the dominant MTOC in the STB. We queried our previously published snRNA-seq dataset^55^ for the expression of genes encoding proteins that are required for and/or spatially define microtubule nucleation and anchoring in other cells. Interestingly, while expression of the major microtubule nucleator *TUBG1* (γ-tubulin), the core component of the γ-tubulin ring complex (γTuRC), increased in STB nuclei, the expression of *NEDD1*, which targets γTuRC to the centrosome and spindle, decreased. We therefore asked whether the Golgi might instead function as the primary MTOC in the STB. At the Golgi, γTuRC is recruited to the cis-Golgi and activated by myomegalin (*PDE4DIP*)^87^, which is itself anchored by AKAP450 (*AKAP9*)^87^, a scaffold that binds to the cis-Golgi in a GM130 (*GOLGA2*)-dependent manner^85^. Expression of each of these three genes was upregulated in trophoblasts on the syncytialization trajectory: *PDE4DIP* and *AKAP9* in CTB-pf nuclei and *GOLGA2* in STB nuclei (**Fig 4E**). *CAMSAP2*, which protects non-centrosomal microtubule minus ends from depolymerization^88^, was also upregulated in CTB-pf and STB nuclei. At the protein level, GM130 average intensity likewise increased in the STB (**Fig S4**), potentially consistent with the increased secretory demands of this hormone-producing cell^89^. Together, these changes indicate that the molecular machinery required for Golgi-based nucleation and minus-end stabilization is transcriptionally upregulated in the cells that form the STB, supporting the possible addition of a Golgi-based MTOC in the STB.

To determine whether the STB Golgi can nucleate microtubules, we performed nocodazole washout experiments, an established method to assess MTOC activity^84^. In CTBs, microtubule-nucleation was predominantly from centrosomes, consistent with the radial network architecture observed (**Fig 4F**). In the STB, however, microtubules nucleated from both the centrosome and the Golgi (**Fig 4F**).

The addition of the Golgi as an MTOC is notable in the context of STB biology. The transcriptional upregulation in CTB-pf of Golgi-stabilized microtubule adaptors, suggests that the machinery for Golgi-based nucleation is assembled in advance of fusion itself, so that newly incorporated CTB Golgi can rapidly contribute to the microtubule-organizing capacity in the STB. The consolidation of Golgi morphology to a compact, bulbous structure in the STB further supports a model in which the Golgi functions simultaneously for secretion and a microtubule-organizing center, with microtubules nucleated at the Golgi surface potentially positioned to serve directly as tracks for outgoing vesicles containing hormone. The integration of the packaging and potential transport of secreted cargo may reflect an efficient spatial-organization mode for a cell with sustained, high-volume secretory demands. This efficient morphology mirrors that observed in another cell with high secretory demands, such as pancreatic beta cells, which also utilize their Golgi as MTOCs^90, 91^. If Golgi-derived microtubules serve as tracks for hormone-containing vesicles, then the proteins that decorate these tracks and the motors that move along them are candidate regulators of STB secretion.

### Conclusions

Here we report the first systematic characterization of microtubule network architecture and nucleation across CTB-to-STB differentiation. We demonstrate that CTB-to-STB differentiation is accompanied by a reorganization of microtubule network architecture, nucleating machinery, and molecular composition that impacts both efficient cell fusion and changes intracellular and secreted hormone levels (**Fig 5**). In CTBs, microtubules form a dense, radially-organized array nucleated from the centrosome, an architecture characteristic of proliferating cells. Upon fusion into the STB, this organization converts to a less aligned, mesh-like network that is nucleated from a restructured Golgi. These changes are already underway in pre-fusion CTBs, suggesting the microtubule network is primed before fusion, with specific MAP expression, tubulin isotype expression, and the transcriptional upregulation of Golgi-microtubule tethering factors, rather than reorganized only afterward. As part of differentiation, the microtubule network architecture changes from an organization associated with cell division to one more aligned with secretion demands. The STB microtubule architecture may also support other trafficking-dependent demands of this highly differentiated cell, such as the distribution of organelles across a multinucleated syncytium^67^, and the transcytosis of maternal IgG across the STB, a process shown to depend on an intact microtubule network in other polarized epithelia^92^. This functional repurposing of the cytoskeleton in the CTB-to-STB transition mirrors what has been documented in neurons, epithelial cells, and skeletal muscle^30, 31^, and here we provide evidence that it contributes to the handling of hCG, one of the STB’s key outputs that is essential for the establishment of pregnancy. Future work is needed to untangle the Fusion defects are a feature of several placenta-associated pregnancy complications, including preeclampsia and fetal growth restriction, in which the STB structure and size are altered^10, 18, 20, 93^, and its secretory and barrier functions are compromised^94^. Our finding that depletion of MAP7 reduces the fusion index raises the possibility that dysregulation of MAPs contributes to the fusion deficiencies observed in these conditions. *MAP7* or *TUBB3* expression appears tightly regulated and therefore potentially vulnerable to the transcriptional dysregulation that accompanies placental disease. Interestingly, a MAP7 family member, *MAP7D3*, was identified as downregulated in RNA sequencing of preeclamptic placentas^95^, suggesting a role in maintaining proper trophoblast function. Similarly, the changes in intracellular β-hCG we observe upon knockdown of either protein point to a microtubule-dependent component of hormone production and/or secretion that, if disrupted in vivo, could impair the maternal physiological adaptations that hCG coordinates in early pregnancy^96^. In summary, these data point to a microtubule network architecture remodeling as an integral part of STB formation and growth that is concurrent with expression of distinct microtubule regulators that appear to have a role in cell-cell fusion and intracellular trafficking in these essential placenta cells.

**Figure 5:**
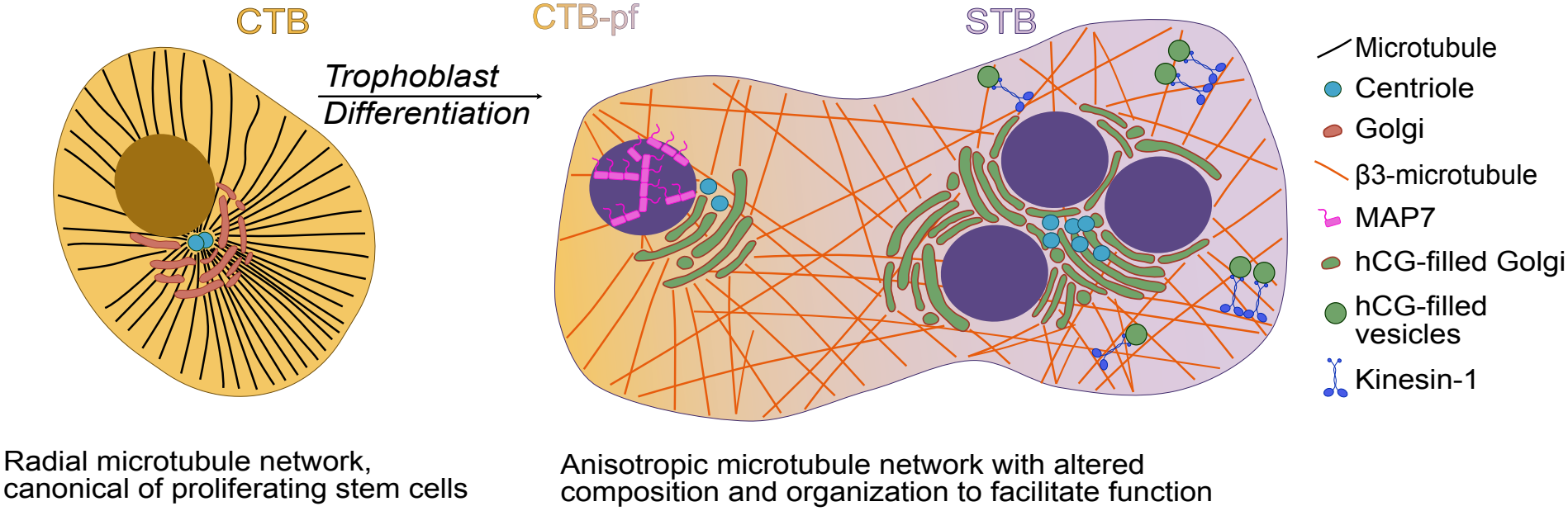
Model. Schematic of changes the microtubule network undertakes during CTB-to-STB differentiation.

## METHODS

### Human tissue samples

This study was approved by the Duke University Health System Institutional Review Board (Pro00113088), and all participants provided written informed consent before donating placental tissue. Placentas were collected from patients undergoing scheduled cesarean deliveries at term at Duke University Medical Center. Immediately after delivery, a cotyledon was dissected from the center of the placenta. Villous tissue samples were washed in PBS to remove excess blood and either placed on ice for trophoblast derivation (see next section) or fixed for 24 hours at 4°C in 4% paraformaldehyde (PFA, Fisher, cat. # BP531-500) and 0.02% glutaraldehyde (Electron Microscopy Sciences, cat. # 111-30-8) in PHEM buffer (60 mM PIPES, 25 mM HEPES, 10 mM EGTA, 2 mM MgSO₄, pH 7.4 with NaOH). Fixed tissue was washed in PBS for at least 24 hours, cryoprotected in 30% sucrose for 24 hours, embedded in O.C.T. compound (Tissue-Tek, cat. # 4583), frozen on dry ice, and cut into 10 µm sections using a cryostat.

### Primary trophoblast derivation and culture

Primary trophoblasts were derived and propagated based on previously published protocols^53, 54^. Primary trophoblasts were derived from villous tissue by manually and enzymatically disrupting the tissue. First, cells were scraped from villus vasculature, washed with DMEM/F12 (Gibco), digested with 0.2% Trypsin (Gibco, cat. # 15090046) while stirring vigorously at 37°C, and passed through a cheese cloth. FBS was added to the flowthrough to 20% (v/v) to inactivate Trypsin. The supernatant was scraped off the cheese cloth and sequentially digested in 1 mg/mL Collagenase V (Sigma, cat. # C9263) while stirring vigorously at 37 °C, then passed through a cheese cloth. The digests were pooled, centrifuged, resuspended in red blood cell lysis buffer and incubated at room temperature for 5 min. The digest was centrifuged, resuspended in DMEM/F12, layered over a 10 – 70% Percoll (Cytiva, cat. # 17089102) gradient and centrifuged. Trophoblast stem cells were found in 20 - 40% layers, washed in PBS, and resuspended in ice-cold Matrigel (Corning, cat. # 356255). ‘Matrigel domes’ (40 µl/well) were plated into 24-well tissue culture plates and covered with 500 µL prewarmed trophoblast organoid medium (TOM+). Organoids were maintained in a humidified incubator at 37°C with 5% CO_2_. Medium was renewed every 2-3 days. Upon initial organoid growth, organoids were dissociated into single cells by incubating in TrypLE Express (Gibco, cat. # 12604013) for 8 min at 37°C followed by mechanical perturbation (pipetting). Cells were resuspended in ice-cold Matrigel, plated into Matrigel domes, and covered with 500 µL prewarmed TOM+. Medium was renewed every 2-3 days with TOM. STBs need attached CTBs to survive^97, 98^, however, to ensure removal of STBs prior to 2D plating, dissociated trophoblasts were passed through a 40 µm cell strainer. TOM is made up of Advanced DMEM/F12 (Gibco, cat. # 12634010) supplemented with 10% FBS (vol/vol; Avantor), 1X B-27 (Gibco, cat. # 17504044), 1X N-2 (Gibco, cat. # 17502001), 1.25 mM N-Acetyl-L-cysteine (Sigma, cat. # A9165), 2 mM GlutaMAX (Gibco, cat. # 35050061), 10 mM Nicotinamide (Sigma, cat. # N0636), 100 µg/ml Primocin (InvivoGen, cat. # ant-pm-1), 50 ng/ml hEGF (PeproTech, cat. # AF-100-15), 100 ng/ml hFGF2 (PeproTech, cat. # 100-18C), 50 ng/ml hHGF (PeproTech, cat. # 100-39), 60 ng/ml R-spondin 1 (PeproTech, cat. # 12038), 2.5 µM Prostaglandin E2 (Tocris, cat. # 2296), 500 nM A 83-01 (Tocris, cat. # 2939), 1.5 µM CHIR 99021 (Tocris, cat. # 4423), and 5 µM Y-27632 (Tocris, cat. # 1254). TOM+ is the same composition, except the concentration of Y-27632 is increased to 10 µM.

### shRNA-mediated knockdown cell lines

Targeted knockdown of MAP7 (CGGTCAGTTTCCACCATGAAT) or TUBB3 (CGAGATGTACGAAGACGACGA) in primary trophoblasts was performed by introducing specific MISSION Lentiviral shRNA transfer plasmid (TRC2 pLKO.5-puro), alongside a scrambled sequence as a control. Lentivirus was produced by transfecting HEK293T cells with transfer, packaging, and envelope plasmids using FuGENE® HD Transfection Reagent (Promega, cat. # E3211). Trophoblast organoids were dissociated into single cells and transduced with Lentivirus for 30 min at 400 rcf, then 1 h at 37°C. Cells were resuspended in ice-cold Matrigel, plated into Matrigel domes, and covered with 500 µL prewarmed TOM+. Organoids were passaged after 3 days, then subjected to puromycin selection, renewing TOM every 2-3 days. After 7 days of selection, and death of negative controls, puromycin was removed and organoids were passaged as normal.

### Nocodazole washout

Trophoblasts grown in 2D were treated with 10 µM nocodazole (Cayman, cat. # 13857 on ice for 30 min to depolymerize microtubules. Nocodazole treatment was washed out with three successive exchanges of PBS, then fresh media was added and microtubules were allowed to regrow for 4 min at 37°C prior to fixation and immunofluorescence. For each experiment three slides were fixed; an untreated control, a nocodazole treated (to ensure network depolymerization), and 4 min after nocodazole washout.

### Secreted β-hCG quantification and knockdown confirmation

Single cells were counted at the time of plating in Matrigel domes to ensure similar cell number per well. Organoids were allowed to proliferate and fuse for 5 days, then conditioned medium was pooled from 4 – 8 wells, centrifuged at 12,000 g for 10 min at 4°C to remove cell debris, and then the supernatant was stored at −20°C until use. Matrigel domes were dissolved using Cell Recovery Solution (Corning, cat. # 354253) for 1 hour at 4°C. Organoids were washed with PBS to remove any extracellular matrix proteins present from the Matrigel. Organoids were lysed in RIPA buffer (50 mM Tris-HCl, pH 7.5; 150 mM NaCl; 1% IGEPAL; 0.5% sodium deoxycholate; 0.1% SDS) supplemented with 200 mM MgCl_2_, 1 mM PMSF, and protease inhibitor cocktail with EDTA (Roche, cat. # 04693116001) rocking for 30 min at 4°C. Lysates were centrifuged at 12,000 g for 10 min at 4°C to remove cell debris, and the supernatant was stored at - 20°C until use. Total protein concentration in lysates was determined by BCA assay (Thermo Scientific, cat. # 23235) and 10 µg of total protein was loaded per lane. For secreted β-hCG, equal volumes of conditioned medium were loaded per lane. Samples were denatured in Laemmli buffer (Bio-Rad, cat. #1610747) + β-mercaptoethanol at 90°C for 5 min, separated on 4–20% Tris-Glycine gels (Bio-Rad, cat. # 4561094), and transferred onto PVDF membranes (Milipore Sigma, cat. # IPVH10100) overnight at 4°C in Towbin buffer (25 mM Tris base, 192 mM glycine, and 20% (v/v) methanol) at 10V. Membranes were blocked for 1 h at room temperature in Intercept TBS Blocking Buffer (LI-COR, cat. # 927-60001), incubated with primary antibodies diluted in blocking buffer for 1 h at room temperature, washed 3 × 5 min in TBST, incubated with IRDye-conjugated secondary antibodies (LI-COR, 1:10,000) diluted in blocking buffer for 1 h at room temperature, washed 3 × 5 min in TBS, and imaged on an Odyssey imager (LI-COR). Band intensities were quantified in ImageJ; β3-tubulin was normalized to β-actin, and secreted β-hCG to SDC1.

### Immunofluorescence

Primary trophoblasts maintained in 3D were dissociated with TrypLE Express and plated on coverslips coated with 1:75 Matrigel. Cells were left to proliferate and spontaneously fuse for 48 h then fixed with either 4% PFA at room temperature for 10 min, or ice-cold methanol at −20°C for 10 min. Samples were permeabilized with 0.5% Triton X-100 in PBS for 10 min at RT and blocked with 5% BSA + 0.1% Tween-20 in PBS (blocking buffer) for 15 min at room temperature. Primary antibodies were diluted in blocking buffer and incubated overnight, gently rocking at 4°C. Primary antibodies against Centrin-3 (clone 3e6, Novus Biologicals, cat. # H00001070-M0), E-cadherin (clone 36/E-Cadherin, BD Biosciences, cat. # 610182), GM130 (proteintech, cat. # 11308-1-AP), β-hCG (clone FB12, eBioscience, cat. # 14-6508-82; proteintech, cat. # 85800-7-RR), Ki-67 (Cell Signaling, cat. # 9129), KIF5B (clone EPR10276(B), abcam, cat. # ab167429), MAP7 (Novus Biologicals, cat. # H00009053-B01P), Syndecan-1 (abcam, cat. # ab130405), α-tubulin (clone YOL1/34, Bio-Rad, cat. # MCA78G), β3-tubulin (clone 2G10, Invitrogen, cat. # MA1-118; abcam, cat. # ab18207), γ-tubulin (clone GTU-88, Sigma-Aldrich, cat. # T5326), YAP1 (clone D8H1X, Cell Signaling, cat. # 14074). Secondary antibodies were diluted to 1:1,000 in blocking buffer with 1 µg/ml Hoechst and incubated for 1 h, gently rocking at 37°C. Secondary antibodies used Coverslips were washed with PBS between all steps and mounted in Prolong Diamond Antifade (Thermo Fisher, cat. # P36970). Images were acquired using an Hamamatsu ORCA-Fusion BT sCMOS camera attached to a Nikon Ti2 stand equipped with a Yokogawa CSU-W1 spinning disk, CFI Plan Apochromat Lambda S 40X, 1.25 NA and 100X, 1.35 NA silicone-immersion lenses, and 405/488/561/640 laser lines. All images were acquired with a z-step of 0.3 µm.

### Anisotropy

Microtubule network organization was quantified by anisotropy with FibrilTool, an ImageJ macro based on the nematic tensor^57^. Analysis was performed in Fiji/ImageJ v2.16.0/1.54p^99^ on a maximum-intensity z projection (MIP) of a 10 µm thick z-stack of the α-tubulin channel. Raw images were analyzed, as FibrilTool uses raw intensity gradients. Regions of interests (ROIs) were circles with 20 µm^2^ area that were randomly placed, excluding nuclei and cell boundaries. For each ROI the macro measured the average array orientation (degrees relative to the image x-axis) and an anisotropy score from 0 (isotropic) to 1 (perfectly aligned).

### Intensity analysis of β-hCG, MAP7, and β3-tubulin, and fusion index

Intensity of β-hCG, MAP7 and β3-tubulin in CTBs and STBs was measured with custom Python scripts using scikit-image v0.26.0 and scikit-learn v1.9.0. Measurements were made on raw MIPs.

#### Defining CTB and STB areas

CTB and STB areas in each image were outlined by hand following cell boundaries marked by E-cadherin or α-tubulin, depending on the experiment. Each outlined area was labeled as a mononucleate CTB or a multinucleate STB.

#### Number of nuclei per area

The number of nuclei in each area was counted by hand and recorded. An overlay image showing all outlined areas and their nuclear counts was saved for each image for doublechecking and for record.

#### β-hCG mask and puncta removal

Candidate β-hCG puncta were identified as described above on the β-hCG MIP after rolling-ball background subtraction (radius of 50 pixels, computed at 4× downsampling), Otsu thresholding, and removal of objects smaller than 20 pixels. Each object was described by 12 features: area, perimeter, eccentricity, solidity, extent, mean, maximum, and integrated intensity, gray-level co-occurrence contrast, homogeneity, and energy (256 gray levels, distance 1)^100^, and distance to the nearest nucleus. Objects were classified by a random forest (300 trees, balanced class weights)^101^ trained on 1,836 manually labeled objects (1,212 true β-hCG signal and 624 background puncta). Objects with a predicted probability of being true β-hCG signal below 0.5 were called background puncta were called background puncta, and set to background in the β-hCG channel.

#### Intensity measurement

For each outlined area, we calculated the mean intensity of β-hCG (puncta excluded) and of MAP7 or β3-tubulin. These were averaged across all areas of the same identity in an image, giving one CTB value and one STB value per image.

#### Fusion index

The fusion index was calculated per image from the hand-counted nuclei, as the total number of STB nuclei divided by the total number of CTB + STB nuclei in the image.

### Golgi morphology

3D Golgi analysis was done on z-stacks of 2D trophoblasts immunostained with DAPI, β-hCG, GM130, and E-cadherin using Python v3.11.15, scikit-image v0.26.0, SciPy v1.17.1, scikit-learn v1.9.0, and Cellpose v4.2.1.1^102^. Code and the trained classifier are available on Github.

#### Nuclear segmentation

Nuclei were segmented in two dimensions from the MIP of the DAPI channel, normalized to its 1st–99.5th percentile.

Segmentation used Cellpose with the default CellposeModel, with nuclear diameter estimated automatically for each image.

#### Cell segmentation

Cell boundaries were defined on MIPs. The foreground was obtained by Otsu thresholding of the summed, normalized, Gaussian-smoothed (σ = 0.32 µm) MIPs of E-cadherin, β-hCG, and GM130. Nuclei were added to the foreground, holes were filled, objects smaller than 5 µm² were removed, and a disk opening (radius of 5 pixels) was applied. Within this foreground, a watershed seeded by the nuclei and run on the smoothed (σ = 1 pixel) normalized E-cadherin MIP defined one region per nucleus.

#### β-hCG mask and puncta removal

Candidate β-hCG puncta were identified as described above on the β-hCG MIP and set to background in the β-hCG channel.

#### Golgi segmentation

GM130 was Gaussian-smoothed in 3D (σ = 0.16 µm laterally, scaled axially). A background was estimated by Gaussian filtering each z-plane separately (σ = 5 µm) and subtracted. The threshold was the median plus 5 standard deviations (1.4826 × MAD) of the background-subtracted signal within cell territories, computed on up to 5 × 10⁶ voxels.

Voxels above threshold within cell territories were labeled as 26-connected 3D objects. Objects smaller than 0.02 µm³ (∼ three voxels) were removed.

#### Golgi measurements

Each Golgi object was assigned to the cell containing most of its voxels, and to the nucleus nearest its centroid. Five measurements were made per object: 1) Volume, and projected area in the x–y plane; 2) In-plane thickness: for each z-plane, the object cross-section was skeletonized, and the width at each skeleton pixel was computed as twice the Euclidean distance to the edge minus one pixel. The object value is the mean over skeleton pixels; 3) Local height: the number of z-planes occupied at each x–y position, averaged over the object’s footprint; 4) Elongation: the square root of the ratio of the two largest eigenvalues of the principal component analysis of voxel coordinates; 5) Mean raw GM130 intensity. Two measurements were made per cell: 1) Circular variance: the sum of Golgi object angles around the nucleus centroid, weighted by object volume (1 − |Σ w·e^(iθ)| / Σw). Values near 0 indicate Golgi on one side, and values near 1 indicate Golgi distributed around the nucleus. Nuclei with fewer than three objects were excluded; 2) Golgi volume per nucleus: the summed volume of all Golgi objects in the cell divided by the number of nuclei in the cell.

### Single-nucleus RNA sequencing

#### Dataset

Processed single-nucleus RNA-sequencing (snRNA-seq) data were obtained from the Gene Expression Omnibus under accession GSE288650^55^. Analysis used the published integrated object combining 2 STBin and 2 STBout libraries from three organoid lines (TO74, TO81 and TO82). Cluster labels were taken from the published Seurat object, and raw unique molecular identifier (UMI) counts were taken from the per-sample CellRanger matrices deposited alongside it (GSM8772419–GSM8772424). Every barcode in the published object was matched to its raw count matrix, so published cluster assignments were joined to raw counts without ambiguity. Nuclei were not re-clustered, integration was not recomputed, and no ambient-RNA correction was applied, so that all results refer to the published cell-type assignments.

#### Definition of the three trophoblast compartments

The published clusters were collapsed into three compartments along the fusion trajectory: CTB (clusters CTB-1, CTB-2, and CTB-3; 8,853 nuclei), CTB-pf (cluster CTB-pf; 2,235 nuclei) and STB (clusters STB-1, STB-2, and STB-3; 16,084 nuclei), giving 27,172 of 33,174 nuclei. The proliferative CTB cluster (CTBp; 6,002 nuclei) was excluded, so that CTB denotes non-proliferative cytotrophoblast.

#### Dot plots

Raw counts were normalized within each nucleus as log1p(counts per 10,000 UMIs), equivalent to the default normalization in Seurat (scale factor 10^4). For each gene, dot size represents the proportion of nuclei in a compartment with at least one UMI for that gene, and dot color represents the mean normalized expression within the compartment, z-scored across the three compartments and clipped at ± 2.5, as in Seurat’s DotPlot function. Dot plots therefore summarize the distribution of expression across nuclei and are presented descriptively.

### Statistical analysis

All experimental values are presented as the mean ± SD. Statistical analyses were performed using GraphPad Prism version 11.0 (GraphPad Software Inc, San Diego, CA, USA). Outliers in each group were identified using ROUT with Q = 1%.

Comparisons between two groups were carried out using Student’s t test with Welch’s correction. P values are listed.

## ACKNOWLEDGMENTS

We thank members of the Gladfelter laboratory for discussions and feedback.

This work was supported by National Institutes of Health grant R01HD118966 to A.S.G.

The authors declare no competing financial interests.

## Author Contributions

V. J. Farmer; conceptualization, methodology, data curation, software, formal analysis, investigation, visualization, writing (original draft, review & editing). K. Gim; investigation. A. S. Gladfelter; supervision, funding acquisition, writing (review & editing).

---

**Figure S1:**
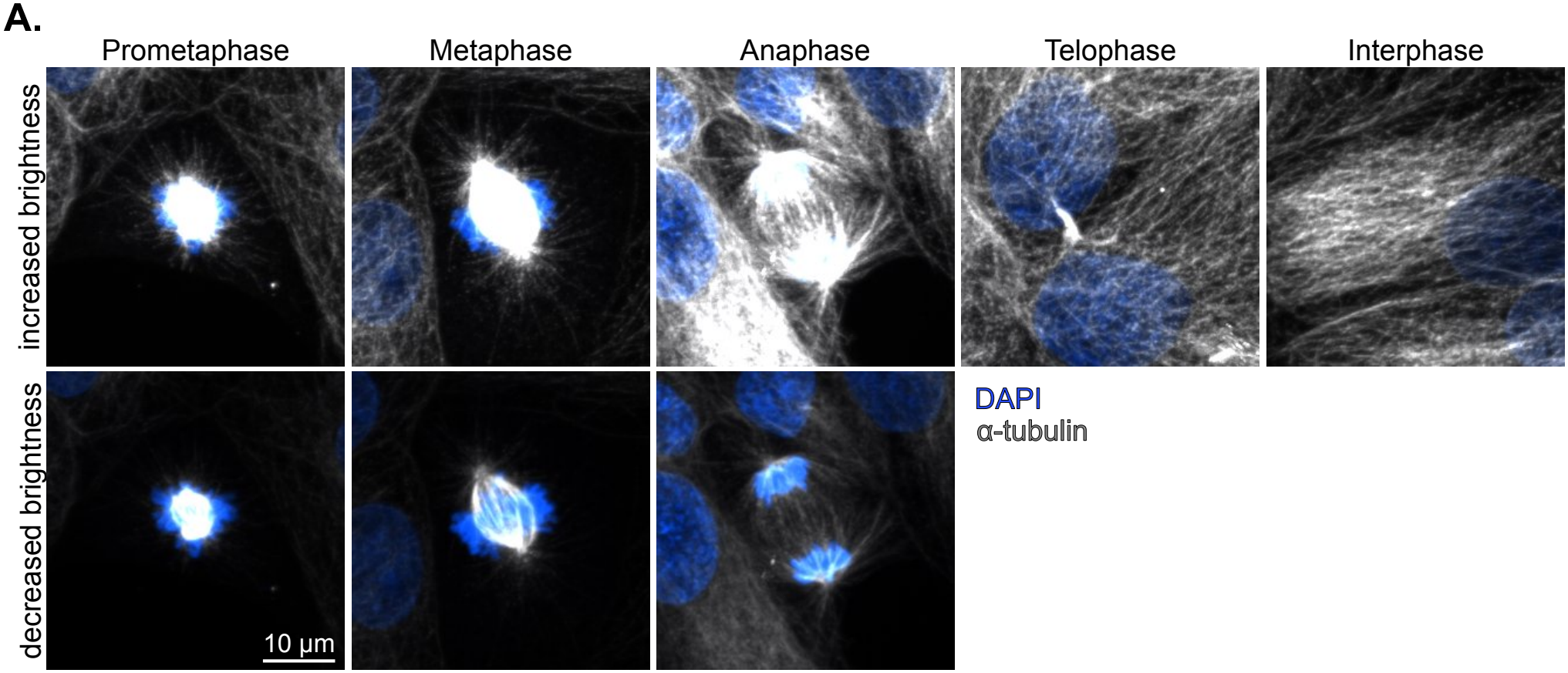
CTB microtubules form canonical mitotic spindles. **A.** Primary trophoblasts plated in 2D, fixed, immunostained for α-tubulin, and imaged at different phases of the cell cycle. Upper row, increased display brightness; lower row, decreased brightness to resolve spindle microtubules.

**Figure S3:**
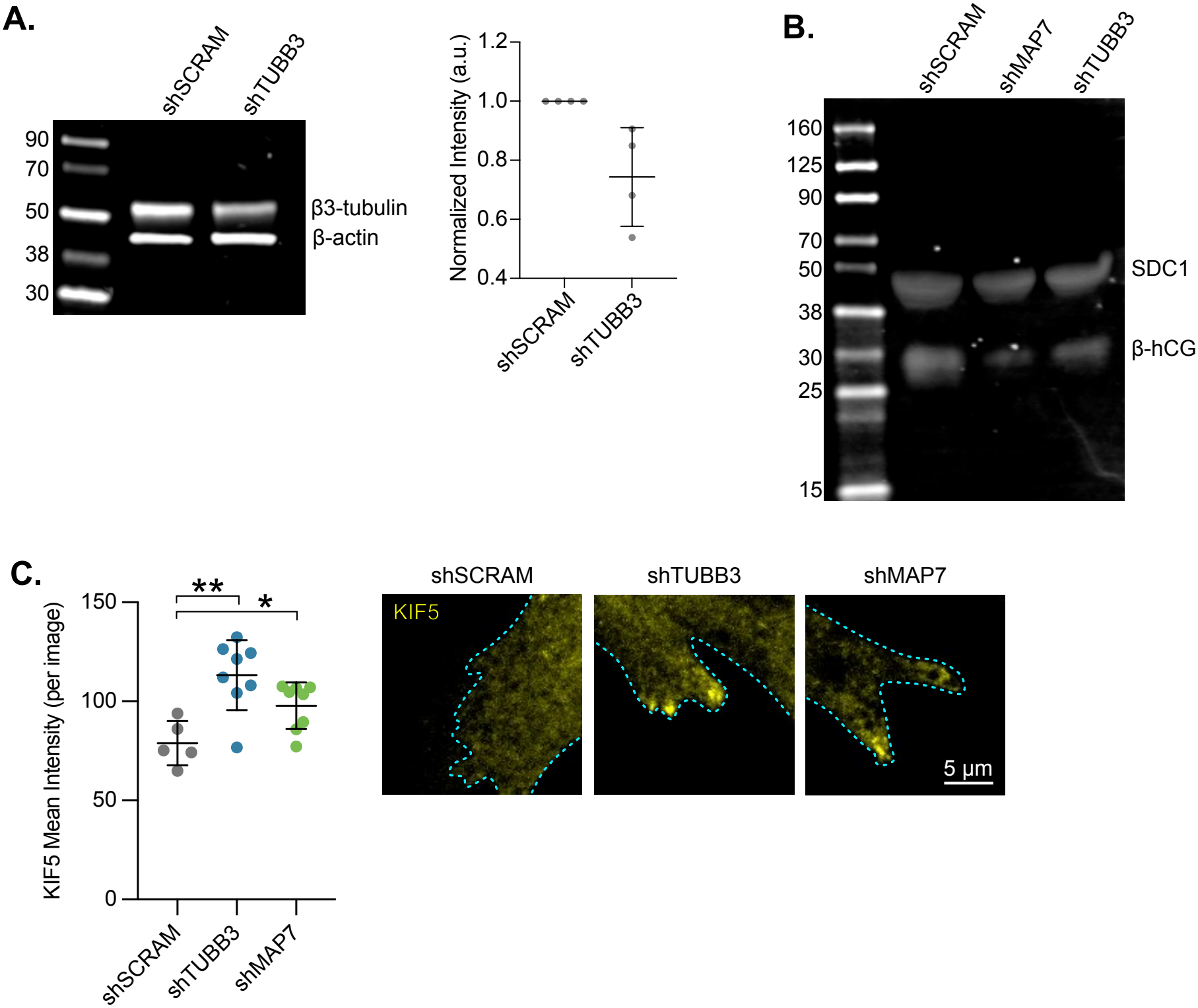
Control for amount of STB for hCG secretion and KIF5B localization is impacted by knockdown of MAP7 or β3-tubulin. **A**. Western blot of lysates from 3D trophoblasts transduced with a scrambled control shRNA or an shRNA targeting *TUBB3*, probed for β3-tubulin with β-actin as a loading control. Right, β3-tubulin intensity normalized to β-actin and expressed relative to shSCRAM within each replicate. Two experimental repeats run in duplicate. **B**. Example control blot for β-hCG secretion using STB marker SDC-1. **C.** Primary trophoblasts transduced with a scrambled control shRNA, or an shRNA targeting *TUBB3* or MAP7, plated in 2D, fixed, and immunostained for kinesin-1, *KIF5B*. Right: Quantification of kinesin-1 intensity. Each point represents the total mean intensity within a single image. 1 experimental repeat. Left: Immunofluorescence of kinesin-1 and cell boundaries are cyan dotted lines.

**Figure S4:**
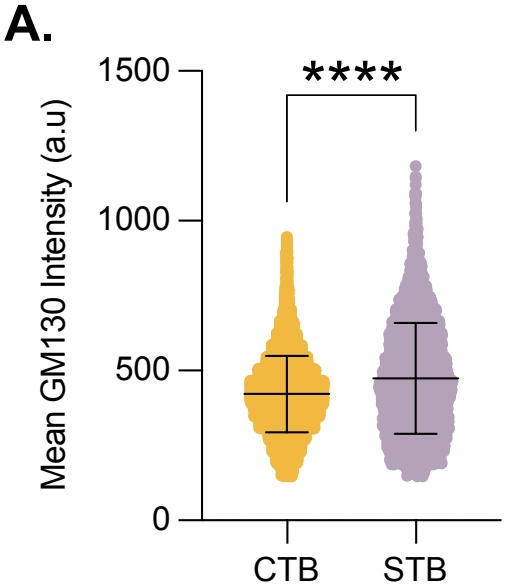
GM130 intensity increases in STB. GM130 fluorescence intensity was quantified in 3D from z-stacks of immunostained 2D trophoblasts. Each point is an individual Golgi object. CTB, 400 ± 100, mean ± SD; STB, 500 ± 200; p < 0.0001, unpaired Welch’s t test.

